# Computational selection of a synthetic Cas9 landing pad enables targeted replacement of *Saccharomyces cerevisiae* CEN3

**DOI:** 10.64898/2026.12.02.770915

**Authors:** Larry Bliss, Duncan Greig

**Author notes:** Corresponding author: Larry Bliss.

## Abstract

CRISPR-Cas9 editing is constrained by the availability of suitable protospacer adjacent motifs (PAMs). We developed a computational method for selecting synthetic landing pads in *Saccharomyces cerevisiae* through large-scale screening for high predicted on-target activity and low off-target risk. Larger searches improved predicted guide properties with diminishing returns. The selected target in its installed sequence context had a predicted Doench score of 0.990 and maximum genome-wide cutting frequency determination (CFD) score of 0.157, combining properties not achieved together by the natural yeast targets examined. It alone met both selection thresholds in a comparison with 27 published landing-pad targets under a common predictive framework.

We tested the method at the AT-rich CEN3 centromere, a demanding locus with limited PAM availability. Identical landing pads flanking CEN3 enabled construction of CEN3-cdeIIΔ and CEN3-cdeI,IIΔ using different repair templates. Diagnostic PCR yielded the expected product in all 20 colonies screened per allele. Sanger sequencing of 2 colonies per allele confirmed both deletions.

**Article summary:** This study presents a computational method for selecting synthetic landing pads, engineered DNA target sites used for precise CRISPR-Cas9 genome editing. The method screens large numbers of candidate sequences for predicted cutting activity and low risk of unintended DNA cleavage. Larger searches identified more favorable candidates, although improvements diminished with increasing computational demands. The selected target also compared favorably with previously published designs. The authors demonstrated the method in *Saccharomyces cerevisiae* by editing a short centromere region difficult to target conventionally. The findings provide a generalizable method for selecting synthetic targets and a reusable approach for editing constrained loci.

## Introduction

*Streptococcus pyogenes* Cas9 introduces a targeted double-strand break using a guide RNA complementary to a 20 nt DNA sequence^1,2^ adjacent to a protospacer adjacent motif (PAM), typically NGG^3^. Where no suitable PAM exists, Cas9 cannot cut, and where the nearest cut site is distant from the intended modification, editing becomes inefficient.

Budding-yeast point centromeres (CENs) direct kinetochore assembly and chromosome segregation^4,5^. Their approximately 117 bp sequences contain 3 centromere-defining elements (CDEs)^6^: CDEI, an 8 bp Cbf1-binding site^7^; CDEII, an AT-rich region associated with the centromeric nucleosome^8^; and CDEIII, containing the essential CBF3-binding site^9^. In CEN3, few suitable NGG sites occur near the intended edits. Because its sequence elements are functionally important, unintended alterations could also complicate interpretation. Precise replacement therefore provides a demanding test of Cas9 targeting.

Synthetic Cas9 target sequences, or landing pads, bypass local PAM constraints by installing a predefined target at the desired genomic position. Finnigan and Thorner^10^ developed the mCAL system, using programmed target sequences derived from human genes and screened them against the yeast genome to enable replacement of multiple loci with a single guide RNA. Hou et al.^11^ developed the Wicket system, combining a Cas9 target with universal homology arms to facilitate integration of metabolic pathway genes. Bourgeois et al.^12^ developed synthetic landing pads for controlled multicopy gene integration, generating artificial target sequences, screening for genomic similarity, and experimentally evaluating 10 candidate guides. Rowe et al.^13^ demonstrated the utility of computationally designed genome-absent target sequences in 4 reusable landing pads for yeast reporter strains. Baek et al.^14^ generated synthetic Cas9 targets using random DNA sequences and computationally assessed their suitability. They experimentally compared 2 candidates before selecting one for multiplex gene integration. Other approaches, including the PCR & Go system of Qi et al.^15^, incorporated predefined Cas9 targets into engineered expression platforms to simplify subsequent gene integration.

These studies established the value of synthetic targets but principally addressed gene replacement or integration^10–15^. Their reported workflows did not combine screening at the scale examined here with systematic evaluation of flanking sequence context for both predicted on-target activity and genome-wide off-target risk. A sequence absent from the reference genome can still resemble potential off-target sites, whereas a specific guide may have poor predicted cutting activity.

We screened 1 billion randomly generated candidate sequences against predefined on-target and off-target criteria. We examined how the best predicted guide properties changed with search size and compared the selected guide with published landing-pad targets under a common scoring framework. Candidate guides passing both filters were evaluated across alternative flanking nucleotide contexts.

To test the approach, we installed identical landing pads on either side of CEN3. Cleavage at both sites excises the intervening centromere and most of the 2 target sequences, while homologous repair installs the replacement allele without adding sequence to the edited centromere and without restoring intact targets for recutting.

We then evaluated native CEN3 targeting limitations and demonstrated the computationally selected landing-pad by building 2 deletion alleles using a single guide and alternative repair templates.

## Materials and methods

### Reference genome and wild-type CEN3 target-site analysis

The point centromere of chromosome III contains no native Cas9 target positioned to meet the editing criteria used here. We enumerated canonical NGG-associated sites on both DNA strands within a 1,000 bp window centered on CEN3. For each site, the predicted Cas9 cut position was compared with the nearest centromere-defining element. A native site was considered usable if its cut site lay within 20 bp of a CDE, its Doench Rule Set 1^16^ score was at least 0.50, and its maximum both-strand cutting frequency determination (CFD) score^17^ was no greater than 0.20. These were predefined operational thresholds rather than experimentally calibrated probabilities of successful editing.

All genome-dependent analyses used the S288C reference genome^18^ (assembly R64; NCBI accession GCF_000146045.2). This was obtained from the Saccharomyces Genome Database (SGD)^19^.

### Computational generation and screening of landing pad sequences

The computational pipeline first searched both strands of the *S. cerevisiae* reference genome to compile a library of naturally occurring 20 nt protospacers adjacent to an NGG PAM. This library was used to assess potential off-target activity by screening candidate landing pad sequences for similarity to existing genomic targets. The search identified 944,171 NGG-associated occurrences, representing 893,267 unique protospacers across both DNA strands.

Random candidate 20 nt protospacer sequences were generated with the synthetic target PAM fixed to CGG. This restriction was informed by preliminary screening, in which most of the highest-scoring candidate targets were associated with CGG PAMs. This suggested that this PAM was particularly favorable for generating sequences with high predicted on-target activity under the scoring model used. Candidates were scored for predicted on-target cleavage using the Doench et al. Rule Set 1 model. This was selected as a computationally tractable framework for screening large numbers of candidate sequences. Although newer predictive models are available, the relative computational simplicity of Rule Set 1 allowed a larger number of candidate sequences to be screened. The objective was to identify a landing pad with high predicted on-target activity and low predicted off-target activity, rather than a unique global optimum. Candidates below 0.98 were discarded.

The corresponding candidate guides were compared against the reference protospacer library on both strands using CFD mismatch and PAM matrices. For each candidate, we identified the genomic site with the highest predicted risk of unintended Cas9 cleavage, using its CFD score to assess off-target activity. Guides with a maximum CFD score greater than 0.20 were excluded. Although synthetic target generation was restricted to CGG, genome-wide off-target screening included all 4 canonical NGG PAM variants (AGG, CGG, GGG, and TGG). Both scoring models provide computational predictions of Cas9 activity rather than experimentally measured cutting efficiencies or off-target cleavage rates.

In total, 5 independent searches were performed using different random seeds. Each search generated and screened 200 million candidate sequences in 100 batches of 2 million to reduce memory requirements. The search therefore tested 1 billion candidate sequences in total. Searches were run on a 2023 MacBook Pro (Apple M2 Pro, 16 GB RAM); the full set of 5 searches completed in under 1 hour, and the batch size of 2 million was chosen to keep memory use within 16 GB.

For candidate guides passing both filters, all 16,384 possible combinations of 4 upstream (5′) bases and 3 downstream (3′) bases were evaluated to examine the predicted effect of local target context. The final installed target comprises a 20 nt protospacer followed by a CGG PAM, within the recorded 30 nt context.

### Comparison with published landing pad designs

Published landing pad and related target sequences were assembled from 6 external studies. A total of 27 published guides and 1 guide generated by the computational pipeline presented here (28 targets in total) were compared against the same native S288C reference genome using maximum CFD scores calculated across both DNA strands. The published sequences were selected from accessible primary sources. As these guides were not randomly sampled from the literature, the comparison was used to illustrate differences in predicted performance rather than to establish absolute statistical superiority. No statistical significance tests were applied to the predicted scores.

The Doench model predicts Cas9 cutting efficiency using a 30 nt DNA sequence, comprising the 20 nt target, its PAM, and neighboring nucleotides. For all 27 published targets, we calculated the maximum predicted Doench score across 16,384 combinations of 4 upstream and 3 downstream flanking nucleotides, while retaining the actual installed-context score for the guide used here. For the published targets, these values represent the highest predicted scores under the tested sequence contexts, not necessarily the contexts used experimentally. This provides a favorable theoretical comparison for the published guides rather than a measurement of their experimental cutting efficiency.

### Yeast strain, landing pad installation, and guide plasmid construction

The engineered strains were derived from an S288C-background haploid parental strain, Table 1. In total, 2 cassettes were integrated into the pericentromere, one immediately upstream and one immediately downstream of CEN3, each carrying a copy of the landing pad together with a selectable marker. The selectable markers were included independently of the Cas9 editing strategy to enable subsequent tracking of the engineered chromosome. They were not involved in Cas9 recognition, cleavage, or the subsequent repair reaction; the landing pad system would function without them. The upstream cassette carried *URA3* and was amplified from pRS406^20^; the downstream cassette carried *natMX* with a constitutively expressed green fluorescent protein (GFP) reporter and was amplified from pYM-N9^21^, Supplementary Table 1. Both primer pairs carried 40 nt homology arms directing integration to the intended positions, Supplementary Table 2. The markers were oriented so that transcription proceeded away from CEN3 and were retained after centromere replacement for subsequent observation of chromosome behavior. The 2 cassettes were integrated sequentially; correct integration was confirmed by junction PCR after each integration (Supplementary Table 2). Transformants carrying the upstream *URA3* cassette were selected on synthetic complete medium lacking uracil, and transformants carrying the downstream *natMX-GFP* cassette were selected on yeast extract-peptone-dextrose (YEPD) containing nourseothricin (100 mg/L).

**Table 1.**
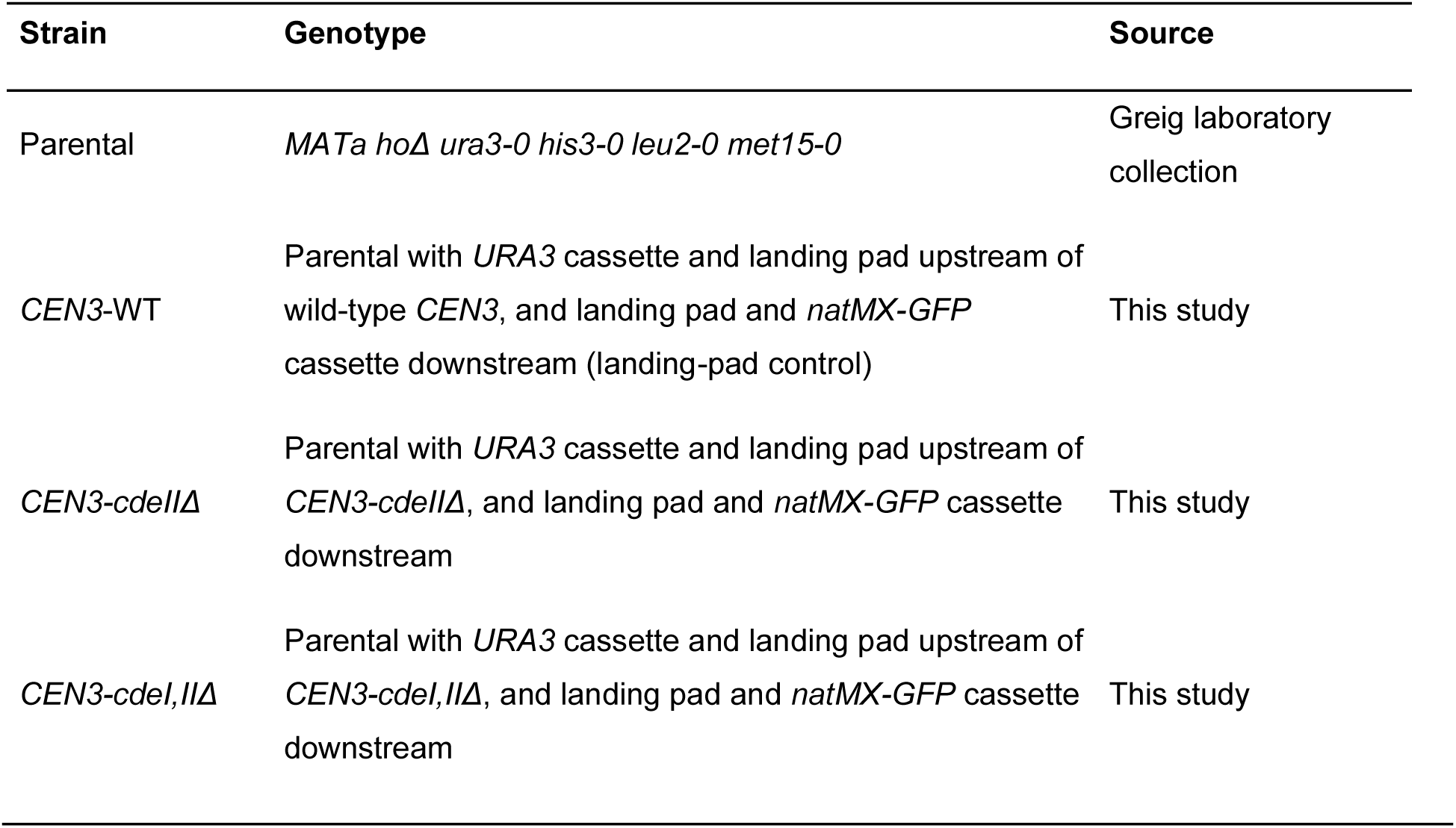
Yeast strains used in this study. *All strains are derived from the parental strain, an S288C-background haploid. CEN3-WT carries landing pads flanking wild-type CEN3 and is the landing-pad control. CEN3-cdeIIΔ and CEN3-cdeI,IIΔ carry the deletion alleles of the same names, made by editing CEN3-WT with the repair templates in Supplementary Table 4. Each allele was confirmed by colony PCR and Sanger sequencing*.

| **Strain** | **Genotype** | **Source** |
|---|---|---|
| Parental | *MATa hoΔ ura3-0 his3-0 leu2-0 met15-0* | Greig laboratory collection |
| *CEN3*-WT | Parental with *URA3* cassette and landing pad upstream of wild-type *CEN3*, and landing pad and *natMX-GFP* cassette downstream (landing-pad control) | This study |
| *CEN3-cdeIIΔ* | Parental with *URA3* cassette and landing pad upstream of *CEN3-cdeIIΔ*, and landing pad and *natMX-GFP* cassette downstream | This study |
| *CEN3-cdeI,IIΔ* | Parental with *URA3* cassette and landing pad upstream of *CEN3-cdeI,IIΔ*, and landing pad and *natMX-GFP* cassette downstream | This study |

Transformation used the lithium acetate, polyethylene glycol, and single-stranded carrier-DNA method^22^. Cultures were grown overnight at 30 °C, washed, and resuspended in lithium acetate; transformation mixtures included polyethylene glycol, lithium acetate, salmon sperm carrier DNA, and the appropriate PCR product. Cells were heat shocked at 42 °C for 40 min before recovery and selection. Drug-resistant transformants were outgrown for 3 h in YEPD before selection where necessary.

Guide sequences were cloned into pAEF5^23^, which carries Cas9, a hygromycin B resistance cassette, and a *SapI*-cloneable guide-RNA site. The 2 oppositely oriented *SapI* sites generate different, non-complementary overhangs upon digestion, enabling directional insertion of the guide sequence while reducing re-ligation of the empty vector. Complementary guide oligonucleotides were phosphorylated, annealed, and ligated into the digested vector, Supplementary Table 3. Ligations were transformed into *Escherichia coli* One Shot TOP10 competent cells (Thermo Fisher Scientific, C404010). Clones were checked by restriction digest and Sanger sequencing. The resulting guide directs Cas9 to both engineered target sites.

### Centromere replacement and verification

Centromere alleles were installed by cotransforming the guide-bearing Cas9 plasmid with a repair template spanning the intended allele. Transformants carrying the plasmid were selected on YEPD containing hygromycin B (300 mg/L). Simultaneous cleavage at both landing pads excises the intervening centromere, and the repair template directs replacement by homologous recombination. Donor templates were supplied as annealed double-stranded oligonucleotides or single-stranded oligonucleotides, using only the corresponding forward oligonucleotide in the latter case, during protocol optimization, Supplementary Table 4. Each donor-template condition was tested in a single transformation. Subsequent editing used 200 pmol of double-stranded donor DNA and 500 ng of plasmid, the conditions selected following protocol optimization. To test guide-dependent cutting, CEN3-WT was also transformed with pAEF5²³ lacking a guide insert or with the guide-bearing pAEF5, without a repair template, and colonies on the selection plates were counted.

CEN3-cdeIIΔ and CEN3-cdeI,IIΔ were constructed by the same procedure and differed only in the repair template supplied. Because the excised fragment lies between the 2 markers, correctly edited clones retain uracil prototrophy and nourseothricin resistance. To estimate editing efficiency, 20 colonies per allele were screened by colony PCR across CEN3 using Taq 2X Master Mix (New England Biolabs, M0270L), with annealing at 64 °C, primers listed in Supplementary Table 2. Products were resolved on 2% agarose and distinguished by size; a representative gel is shown in Supplementary Figure 1. In addition, 2 colonies per allele, together with the landing-pad control, were screened further by Sanger sequencing. The CEN3 region was amplified from each colony with Phusion DNA polymerase (New England Biolabs, M0531S) at an annealing temperature of 64 °C, and the amplicon was sequenced in both directions (Source BioScience). Chromatograms were base-called and quality-trimmed using the Mott algorithm (error cutoff 0.05). Forward and reverse reads were merged into a colony consensus. Consensus sequences were compared with the landing-pad control and with the repair templates (Supplementary Table 4), confirming the intended edits. The native CEN3 sequence in the control was verified against the S288C reference (NC_001135). Confirmed strains were stored.

### Use of generative artificial intelligence

The computational methods described above were designed and implemented by the authors without the use of generative artificial intelligence. Claude Opus 5.5, Anthropic, was subsequently used to refine the code, to assist in identifying and correcting errors, and to revise file-path handling and in-code documentation for deposition. It was not used to design the study, to generate or analyze experimental data, to produce or modify figures, or to formulate the scoring and search criteria. All analyses were re-run after these revisions and all reported results were verified by the authors, who take full responsibility for the accuracy, integrity and originality of the work.

## Results

### No native Cas9 target site meets the CEN3 design criteria

The target landscape in a 1,000 bp window centered on CEN3 contained 50 NGG-associated cut sites, comprising 17 on the forward strand and 33 on the reverse strand, Figure 1. Sites were assessed against 3 criteria: a cut within 20 bp of a centromere-defining element, a predicted Doench score of at least 0.50, and a maximum genome-wide CFD score of no more than 0.20. Only 1 site produced a cut within 20 bp of a centromere element, and this site cut within CDEIII itself. It had a predicted Doench cleavage-efficiency score of 0.117, below the minimum threshold of 0.50, and a maximum both-strand CFD score of 0.586, exceeding the off-target ceiling of 0.20. Consequently, none of the 50 native sites satisfied all 3 criteria. No native site combined a suitable cut position with sufficiently high predicted efficiency and specificity.

**Figure 1.**
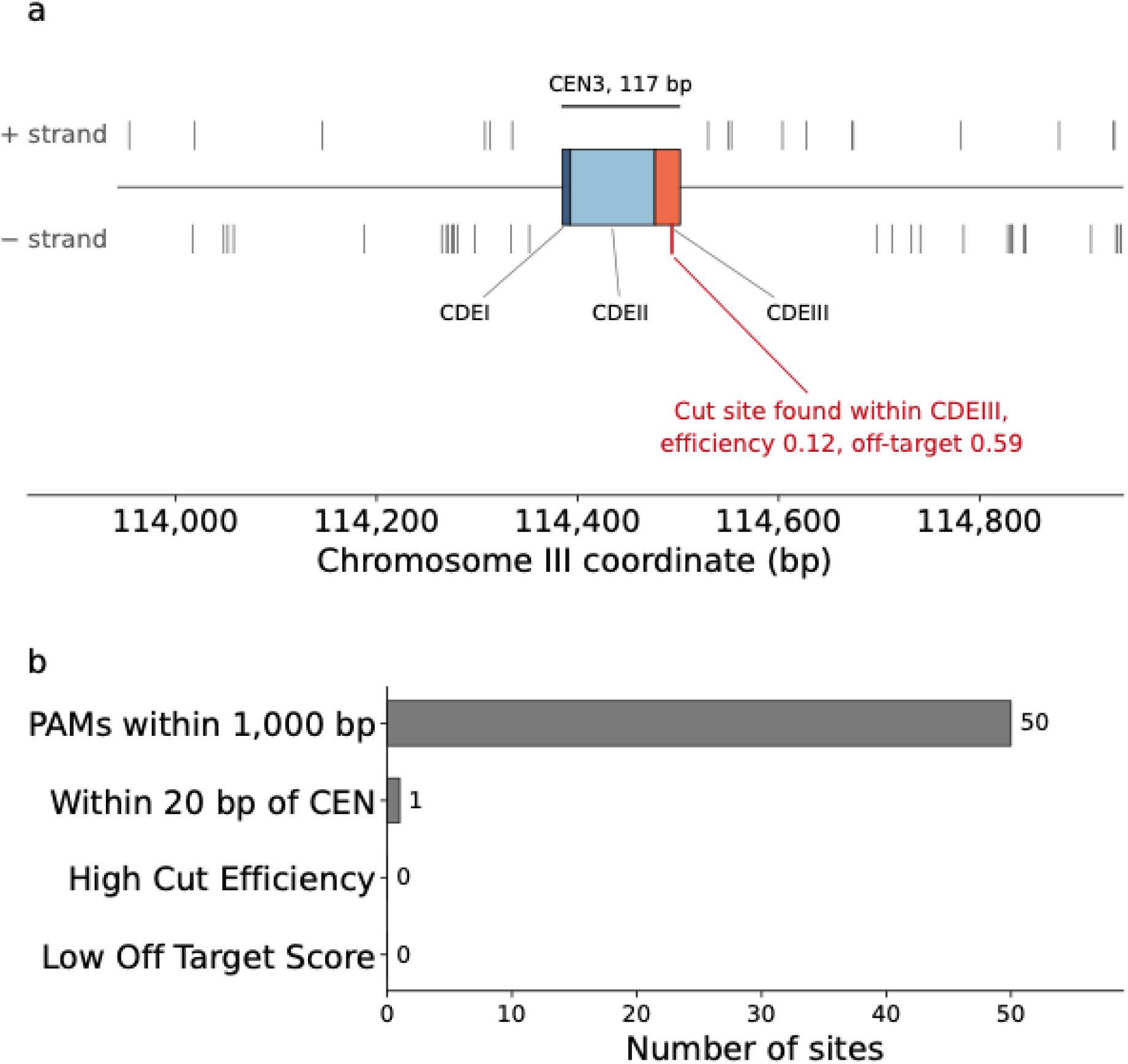
Native CEN3 PAM availability and guide-site filtering. (a) Canonical NGG-associated cut positions in a 1,000 bp window centered on chromosome III CEN3. Ticks above and below the sequence denote sites on the 2 DNA strands. The CDEI, CDEII, and CDEIII elements and the single nearby cut within CDEIII are indicated. The nearby cut has a Doench Rule Set 1 prediction of 0.117 and a maximum both-strand CFD score of 0.586. (b) Sequential application of distance (≤ 20 bp), predicted on-target efficiency (Doench ≥ 0.50), and predicted off-target specificity (maximum CFD ≤ 0.20) leaves no usable native site. Alt text: Figure with 2 panels. Panel a shows the 1,000 bp window around CEN3 on chromosome III, with the centromere elements CDEI, CDEII, and CDEIII and tick marks for each NGG-associated cut site on the plus and minus strands. A single cut site, in CDEIII, is highlighted in red with its predicted efficiency and off-target score. Panel b is a bar chart of sites remaining after each filter: 50 sites in the window, 1 within 20 bp of a centromere element, and none passing the efficiency or off-target filters.

The difficulty of editing CEN3 arises directly from its AT-rich sequence and the functional constraints on its conserved elements. CEN3 is 86.3% AT across its 117 base pairs. The bias is concentrated in CDEII, an 84 bp linker element that is 92.9% AT and contains no GG or CC dinucleotide on either strand. CDEII therefore contains no canonical Cas9 NGG motif. The single suitable-position cut falls in the conserved CDEIII core and scores poorly under both predictive models. Thus, the sequence composition that contributes to centromere structure also makes this short region recalcitrant to Cas9 editing.

### A large-scale screen identifies landing pads satisfying both filters

No native Cas9 target site at CEN3 met the required criteria for cut position, predicted efficiency, and specificity. We therefore designed Cas9 landing pad sequences for insertion into the DNA flanking the centromere. This inverted the usual constraint: instead of identifying a suitable natural target near the region of interest, a predefined target was placed at the required position. Landing pads were designed to combine high predicted cleavage activity with sufficiently little sequence similarity to the reference genome to minimize unintended cleavage.

Each of 5 independent searches generated 200 million candidate sequences. Across the 5 runs, a mean of 38,621 candidates per run passed the Doench ≥ 0.98 filter, corresponding to approximately 1 in every 5,179 generated candidates. Screening these candidates against both strands of the SGD reference genome retained 26,702 sequences meeting both the predicted cutting-efficiency and off-target thresholds across 5 independent searches, Figure 2a. This corresponds to an overall yield of approximately 1 passing guide per 37,450 generated candidates, under the thresholds.

The top 25 generated landing pad candidates were evaluated alongside the top 100 naturally occurring genome-wide targets, Figure 2b. Some natural targets had predicted off-target scores comparable to those of the generated candidates. However, none combined these with equally high predicted cutting efficiency.

**Figure 2.**
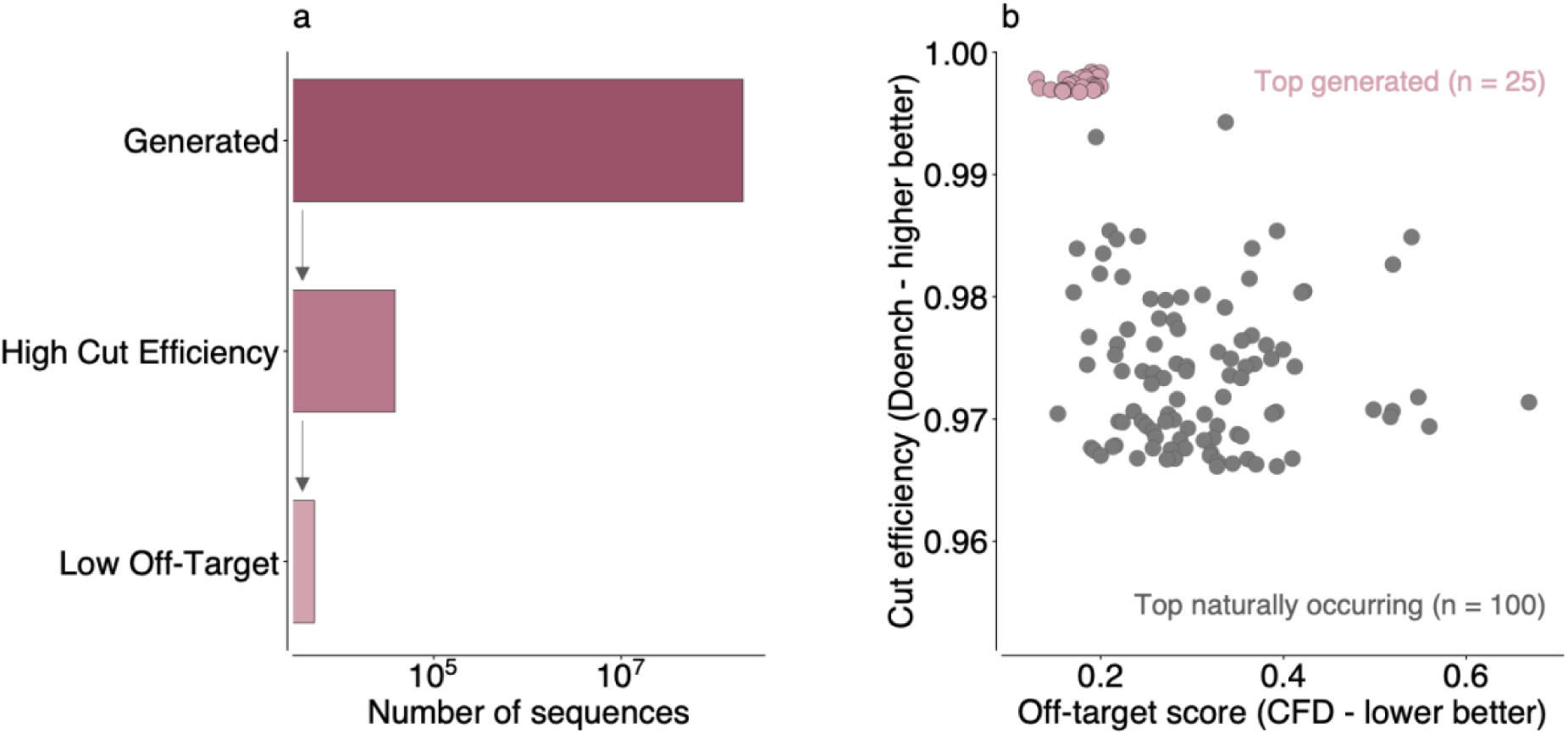
Generation and filtering of Cas9 landing pad targets. (a) Mean numbers of sequences generated, retained after the on-target filter (Doench ≥ 0.98), and retained after the both-strand off-target filter (maximum CFD ≤ 0.20), across 5 searches of 200 million candidates each. Final mean survivors per run: 5,340.4; pooled survivors: 26,702. (b) The top 25 generated targets passing both filters and top 100 naturally occurring genome-wide targets are plotted by predicted Doench score and maximum both-strand CFD. Targets were ranked by descending Doench score, with lower maximum CFD used to break ties. Generated targets were scored using their sampled flanking contexts, whereas natural targets were scored using their genomic contexts, excluding the intended genomic occurrence from off-target scoring. The comparison is computational; it does not represent experimental cleavage measurements. Alt text: Figure with 2 panels. Panel a is a horizontal bar chart on a log scale of the mean number of sequences generated, retained after the Doench filter, and retained after the CFD filter across 5 searches of 200 million candidates. Panel b is a scatter plot of predicted Doench score against maximum CFD for the top 25 generated targets and the top 100 natural genomic targets.

### Increasing the search size improves predicted guide properties with diminishing returns

To examine the effect of search size, we tracked the highest predicted Doench score and the lowest predicted off-target CFD score as the computational search was expanded, Figure 3. Only candidate guides meeting both selection thresholds (Doench ≥ 0.98 and CFD ≤ 0.20) were included in this analysis. Both measures improved as the search size increased. Predicted on-target activity approached a plateau, whereas predicted off-target specificity continued to improve, although at a diminishing rate. As the search size increased from 100,000 to 1 billion candidate sequences, the highest predicted Doench score increased from 0.990 to 0.998, while the lowest predicted off-target CFD score decreased from 0.150 to 0.084. The search was limited to 1 billion candidates, performed as 5 independent searches of 200 million sequences. This offered a practical compromise between identifying higher-scoring candidates and the computational resources required. The results do not establish a globally optimal search size.

**Figure 3.**
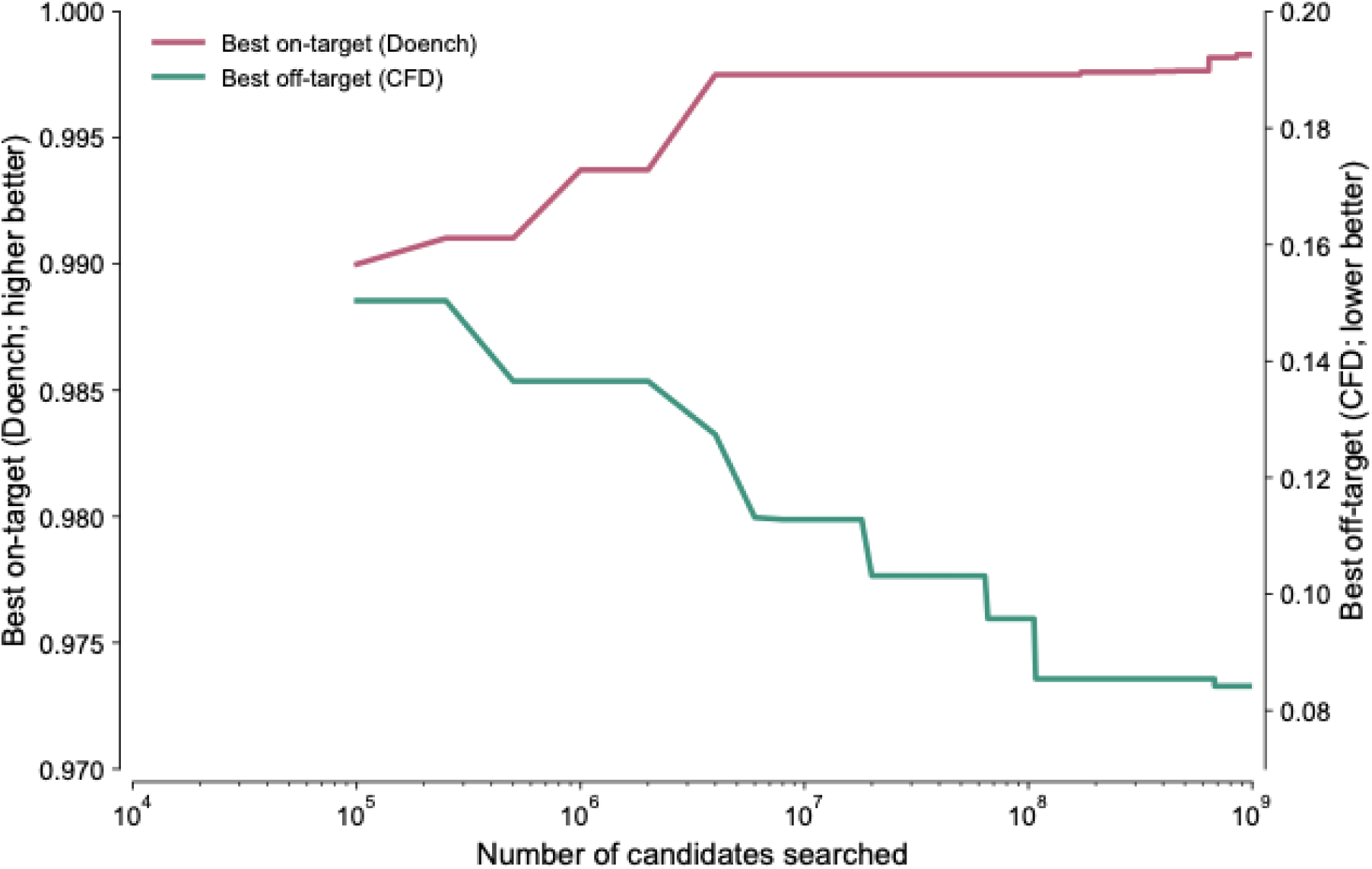
Effect of computational search size on predicted Cas9 landing-pad guide quality. The highest predicted on-target Doench score and lowest predicted off-target CFD score are plotted against the number of candidate sequences searched. Only guides meeting both selection thresholds, Doench ≥ 0.98 and maximum genome-wide CFD ≤ 0.20, were included. Overall, 5 independent searches of 200 million candidate sequences were performed, giving a total of 1 billion sequences. Results from the 5 searches were combined to show the best scores identified as the total search size increased. The 2 curves represent the best values for each scoring metric and do not necessarily correspond to the same guide sequence. Both measures are computational predictions rather than experimentally measured Cas9 activity. Alt text: Line graph of the highest predicted Doench score and the lowest predicted CFD score against the number of candidate sequences searched, up to 1 billion. The Doench curve approaches a plateau near 0.998 while the CFD curve keeps falling, to 0.084, at a diminishing rate.

### The landing pad guide has high predicted activity and low native-genome matching

The landing pad protospacer selected for installation was GTAGCAAAAGAGCTGCACCG, adjacent to a CGG PAM. The recorded installed 30 nt context was CATGGTAGCAAAAGAGCTGCACCGCGGTCG. The predicted on-target Doench score was 0.990, and its maximum both-strand native-genome CFD score was 0.157. The guide therefore passed the final design thresholds of Doench ≥ 0.98 and CFD ≤ 0.20. It was a high-quality member of a large feasible set, not the unique mathematical optimum.

### The designed guide compares favorably under a common predictive framework

To place the designed target in the context of previous landing pad approaches, 27 published targets from 6 external studies were evaluated alongside the guide used here, Figure 4 and Supplementary Table 5. Our installed guide had a maximum CFD score below 0.20, and its installed-context Doench score exceeded 0.98. None of the 27 published targets met both thresholds, even when each was assessed using its highest predicted Doench score across all possible flanking contexts.

**Figure 4.**
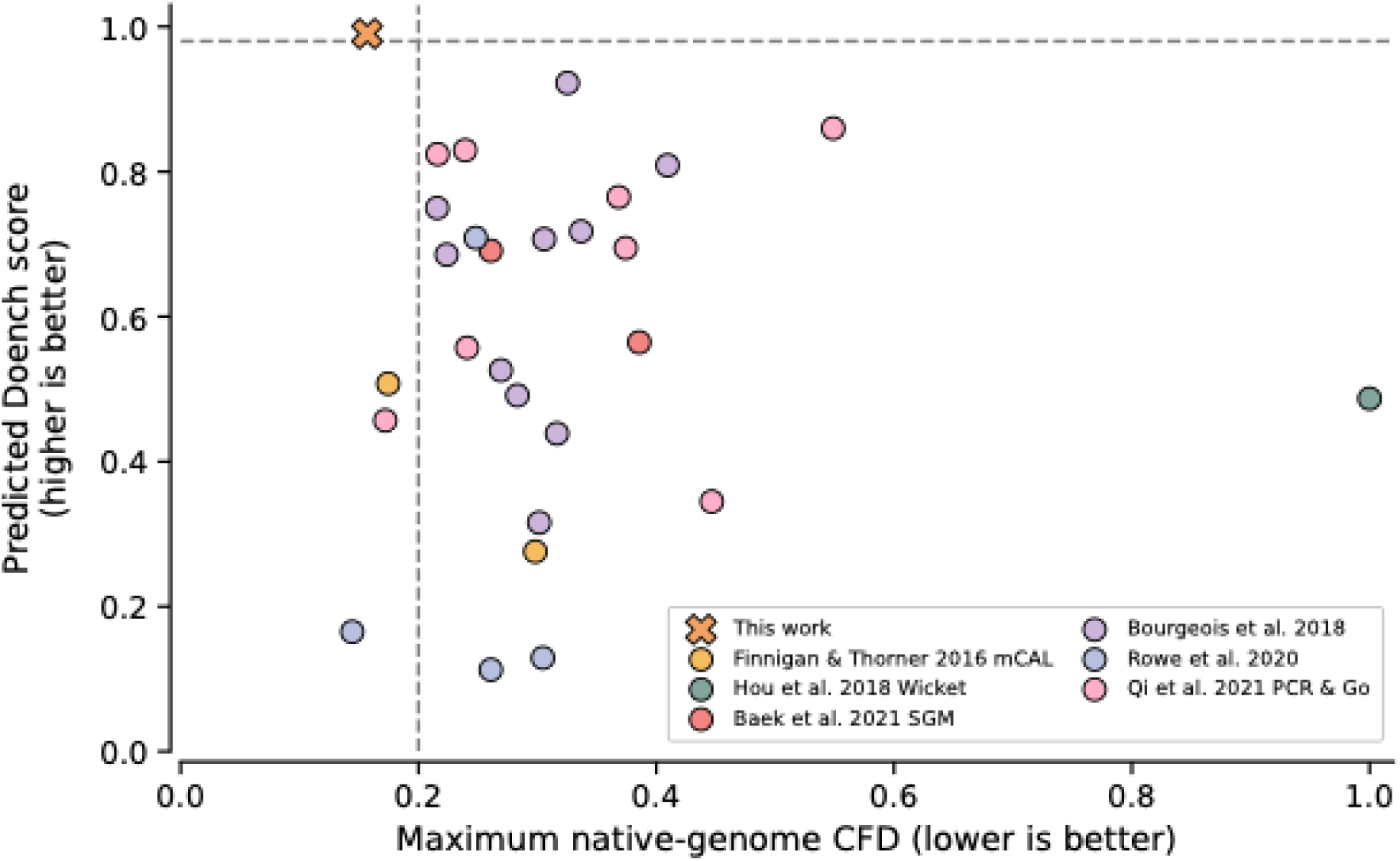
Predicted properties of published landing pad designs. Maximum native-genome CFD score (lower indicates less predicted off-target matching) plotted against predicted Doench score for 28 landing pad sequences. The 27 targets reported in 6 external publications were assigned their highest predicted Doench score across 16,384 hypothetical flanking contexts; the guide used here was scored using its installed 30 nt context. The vertical and horizontal dashed lines indicate the predefined maximum CFD threshold of 0.20 and minimum Doench threshold of 0.98, respectively. The cross identifies the installed CEN3 guide. Published-target scores represent theoretical best-case contexts rather than necessarily the sequences used experimentally. The comparison is computational and does not measure cleavage or editing efficiency. Alt text: Scatter plot of predicted Doench score against maximum native-genome CFD for 28 landing-pad sequences, with dashed lines at CFD ≤ 0.20 and Doench ≥ 0.98. The installed guide, marked with a cross, is the only point in the region that meets both thresholds. The 27 published targets from 6 studies fall outside that region.

### A single guide enabled construction of 2 edited CEN3 alleles

The selected landing pad sequence was integrated immediately upstream and downstream of CEN3 on chromosome III, flanked by *URA3* and *natMX-GFP*, respectively. Of the 2 landing pads, 1 was inserted in the reverse orientation so that the protospacers faced inward toward CEN3. Cleavage at both sites therefore excised the centromere together with most of the landing pad sequences, preventing further Cas9 cleavage following repair. The *URA3* and *natMX-GFP* cassettes were oriented to transcribe away from the centromere to minimize potential interference with its function, Figure 5.

**Figure 5.**
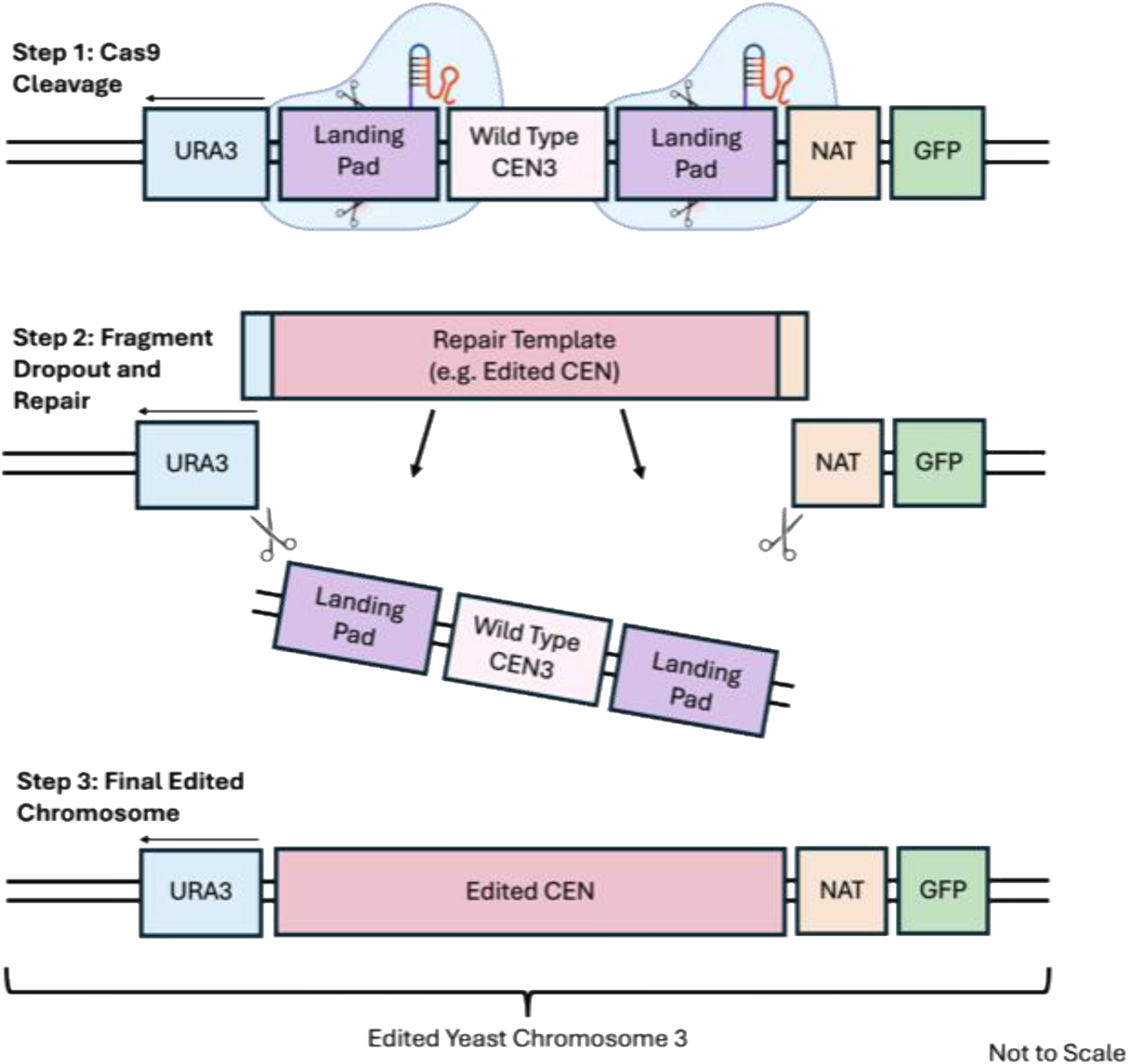
Schematic of CEN3 replacement using dual landing pads. Landing pads were inserted immediately upstream and downstream of the wild-type CEN3 sequence, with their protospacers facing inward such that cleavage excised most of both target sequences, preventing further Cas9 cleavage following repair. The upstream cassette contained URA3, with an arrow indicating its transcription away from CEN3, while the downstream cassette contained natMX and constitutively expressed GFP. Cas9 cleavage at both landing pads excised the wild-type CEN3 sequence. A repair template containing the edited CEN3 allele and flanking regions of homology then directed replacement by homologous recombination. The diagram is not drawn to scale. Alt text: Schematic with 3 steps. First: Cas9 cuts at identical landing pads flanking wild-type CEN3 between a URA3 cassette and a natMX-GFP cassette. Second: the excised fragment drops out and a repair template with flanking homology directs repair. Third: the final chromosome carries the edited CEN3 between URA3 and natMX-GFP.

Cutting was first assessed by transforming the landing pad strain retaining wild-type CEN3 with either a Cas9 plasmid lacking the targeting guide or the guide-bearing Cas9 plasmid. Neither transformation included a repair template. The plasmid lacking the guide yielded 4,560 colonies, whereas the guide-bearing plasmid yielded only 21 colonies. This reduction is consistent with guide-dependent Cas9 cleavage at the engineered landing pads, although the relative contributions of DNA double-strand breaks and centromere loss cannot be distinguished. When a double-stranded repair template was supplied, colony recovery increased to 2,214 colonies. These observations support Cas9-dependent cutting and donor-mediated repair, but as each condition was tested in a single transformation, the differences in colony recovery should be interpreted cautiously.

Using the same landing pad, 2 deletion alleles were constructed by varying only the repair template: CEN3-cdeIIΔ and CEN3-cdeI,IIΔ. Diagnostic PCR produced a 428 bp amplicon for the landing pad control CEN3-WT, compared with the expected products of 304 bp and 294 bp for CEN3-cdeIIΔ and CEN3-cdeI,IIΔ, respectively. All 20 colonies screened for each deletion produced the expected diagnostic-PCR band, as shown in the representative gel in Supplementary Figure 1. Sanger sequencing of the diagnostic amplicons from 2 colonies per allele, each read in both directions, confirmed the intended edits.

Together, these results demonstrate that a single computationally selected guide can be reused to generate distinct, sequence-verified CEN3 alleles through donor-directed replacement, without introducing additional sequence into the edited centromere. By changing only the repair template, the approach enables flexible modification of a locus previously unsuitable for conventional Cas9 targeting.

## Discussion

CEN3 was selected as a stringent test of whether a synthetic landing pad could enable precise sequence replacement at a locus poorly served by natural Cas9 targets. Its short, AT-rich, functionally constrained sequence leaves very few options for cleavage close to the intended edit. CDEII contains no canonical NGG motif, and the only cut within the specified distance of a centromere element falls in conserved CDEIII and fails both predictive activity and specificity criteria. This makes CEN3 a demanding test of whether a landing pad can decouple the location of an edit from native PAM availability.

Landing pads are not a new idea, and previous yeast systems established their usefulness for gene replacement and repeated integration. The principal contribution of this work was generating and screening large numbers of candidate sequences to identify guides with high predicted on-target activity and low off-target risk. Screening increasing numbers of candidates improved the best predicted guide properties, particularly off-target specificity, but showed diminishing returns. The 1-billion-sequence search was therefore chosen as a practical compromise between identifying more favorable candidates and the computational resources required to find them, rather than as a demonstrated optimal search size. Under a common predictive framework, the installed guide met both selection criteria, whereas none of the 27 published landing-pad targets examined met both criteria. This comparison supports the ability of the workflow to identify candidates with favorable predicted properties but does not establish experimentally superior cutting or editing efficiency.

The 2 CEN3 alleles, CEN3-cdeIIΔ and CEN3-cdeI,IIΔ, were generated using the same guide, with 2 donor templates differing only in their encoded replacement sequences. Guide expression strongly reduced colony recovery without donor DNA, whereas provision of a double-stranded donor restored colony formation, consistent with Cas9-dependent cleavage and homologous repair. All 20 colonies screened for each allele produced the expected diagnostic-PCR product, and Sanger sequencing confirmed the correct edits in the 4 transformants tested. These results demonstrate the feasibility of the landing-pad approach at a challenging genomic locus.

The immediate utility of the approach lies in installing a computationally selected landing pad where conventional guide design provides no acceptable native site. Once a landing pad-bearing strain has been made, the same guide can be reused with different repair templates to generate additional alleles, therefore the method is most useful when a constrained locus needs to be edited repeatedly, rather than when a single modification is needed.

## Data availability

Strains and plasmids are available upon request. The computational design, screening, and analysis were implemented in Python. The source code and the deposited source-data tables are archived at Zenodo (DOI: 10.5281/zenodo.24757578)^24^ and are also available on GitHub at https://github.com/larrybl/CRISPR-Landing-Pad-Design under an MIT license. Figures 1, 2 and 4 are regenerated by the analysis script from the random seeds recorded in the code; Figure 3 is plotted from the deposited search checkpoint table, because reproducing the search history of 1 billion candidates requires several hours of computation. Raw Sanger chromatograms (.ab1) for the landing-pad control and the 2 sequence-verified colonies per CEN3 allele, read in both directions, are provided in the same repository within Sanger Sequencing Files.

## Acknowledgments

We thank Gilles Fischer and Francisco Cubillos for providing plasmid pAEF5. Generative artificial intelligence (Claude Opus 5.5, Anthropic) was used to refine and check the analysis code, as described in Materials and methods.

## Supplementary Data

**Supplementary Figure 1.**
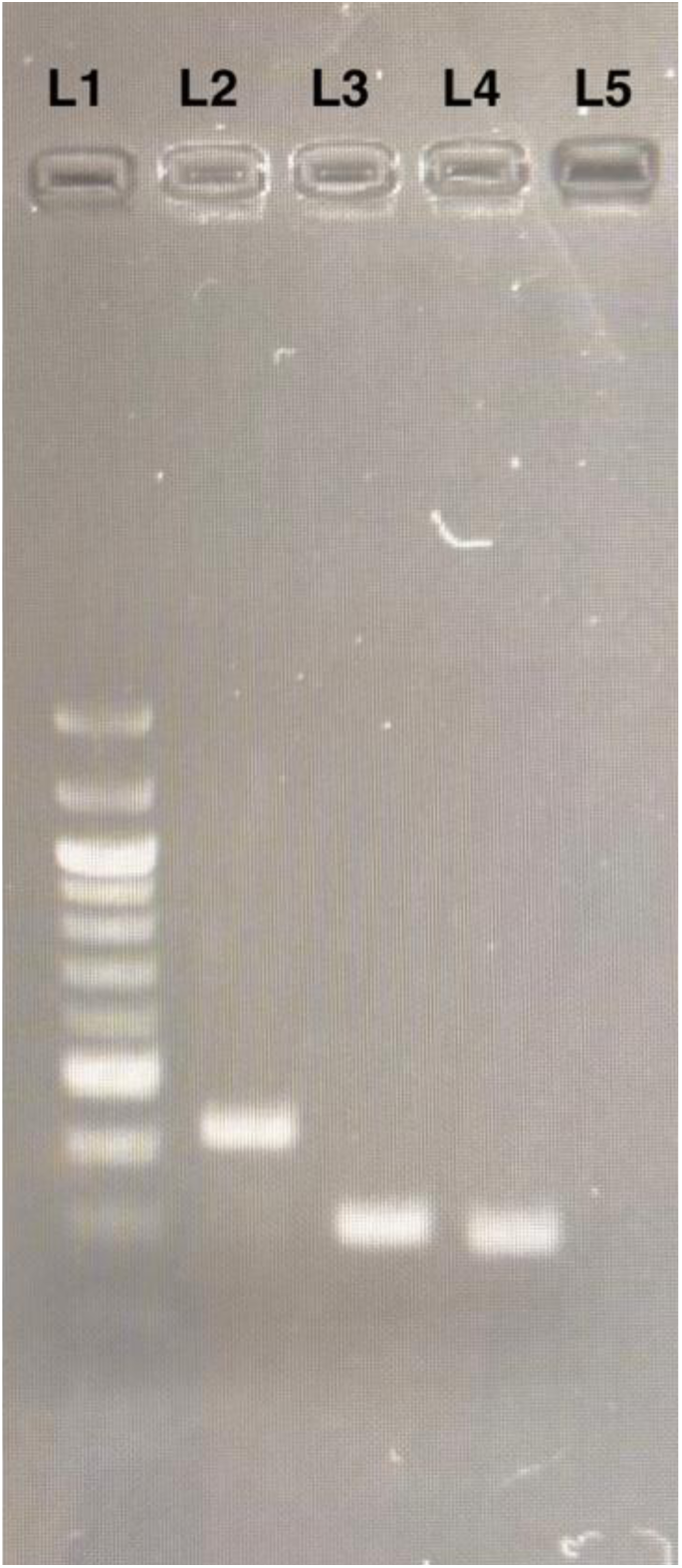
Colony PCR across CEN3 distinguishes the edited alleles by product size. Representative colony PCR across CEN3, on 2% agarose. Lanes: L1, New England Biolabs (NEB) 100 bp ladder; L2, landing-pad control retaining wild-type CEN3 (428 bp); L3, CEN3-cdeIIΔ (304 bp); L4, CEN3-cdeI,IIΔ (294 bp); L5, no template control. A single colony per strain is shown; 20 colonies screened per edited allele gave the expected product. Amplifying primers are listed in Supplementary Table 2. Alt text: Photograph of a 2% agarose gel with 5 lanes: a size ladder, a higher band for the wild-type control, 2 lower bands of similar size for the deletion alleles, and an empty no-template lane.

**Supplementary Table 1.** Plasmids used for CEN3 landing-pad construction and editing.

| **Plasmid name** | **Relevant features** | **Purpose** | **Reference** |
|---|---|---|---|
| pRS406 | *URA3* integrative vector | Template for upstream *URA3* cassette | Sikorski & Hieter 1989<sup>20</sup> |
| pYM-N9 | *natMX* and constitutively expressed *GFP* | Template for downstream *natMX-GFP* cassette | Janke et al. 2004<sup>21</sup> |
| pAEF5 | Cas9, guide RNA cassette, selectable marker | CRISPR/Cas9 editing of CEN3 | Agier et al. 2021<sup>23</sup> |

*pRS406 and pYM-N9 were the templates for the upstream URA3 and downstream natMX-GFP cassettes. pAEF5 carries Cas9, a guide-RNA cloning site, and a hygromycin B resistance cassette.*

**Supplementary Table 2.**
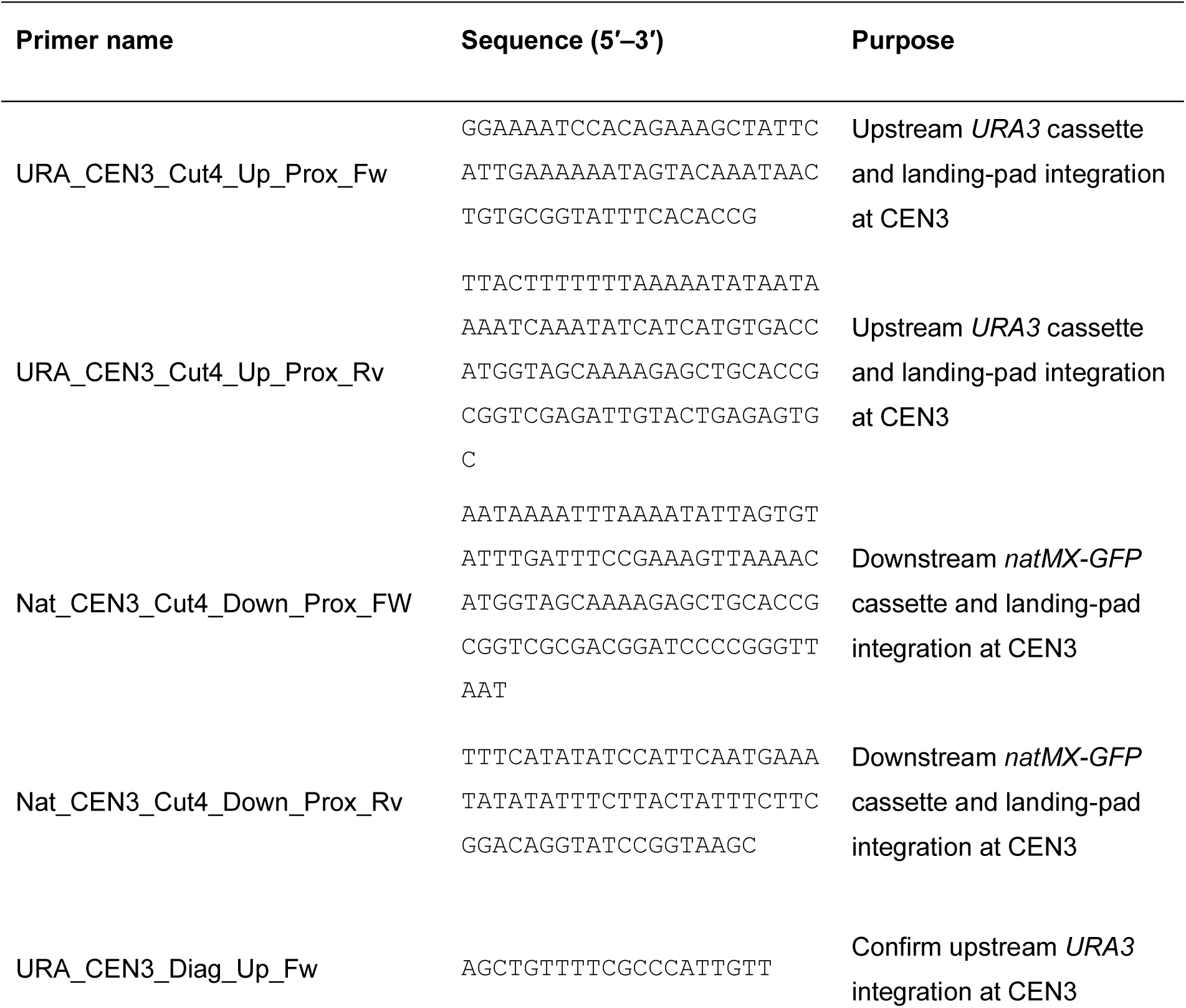
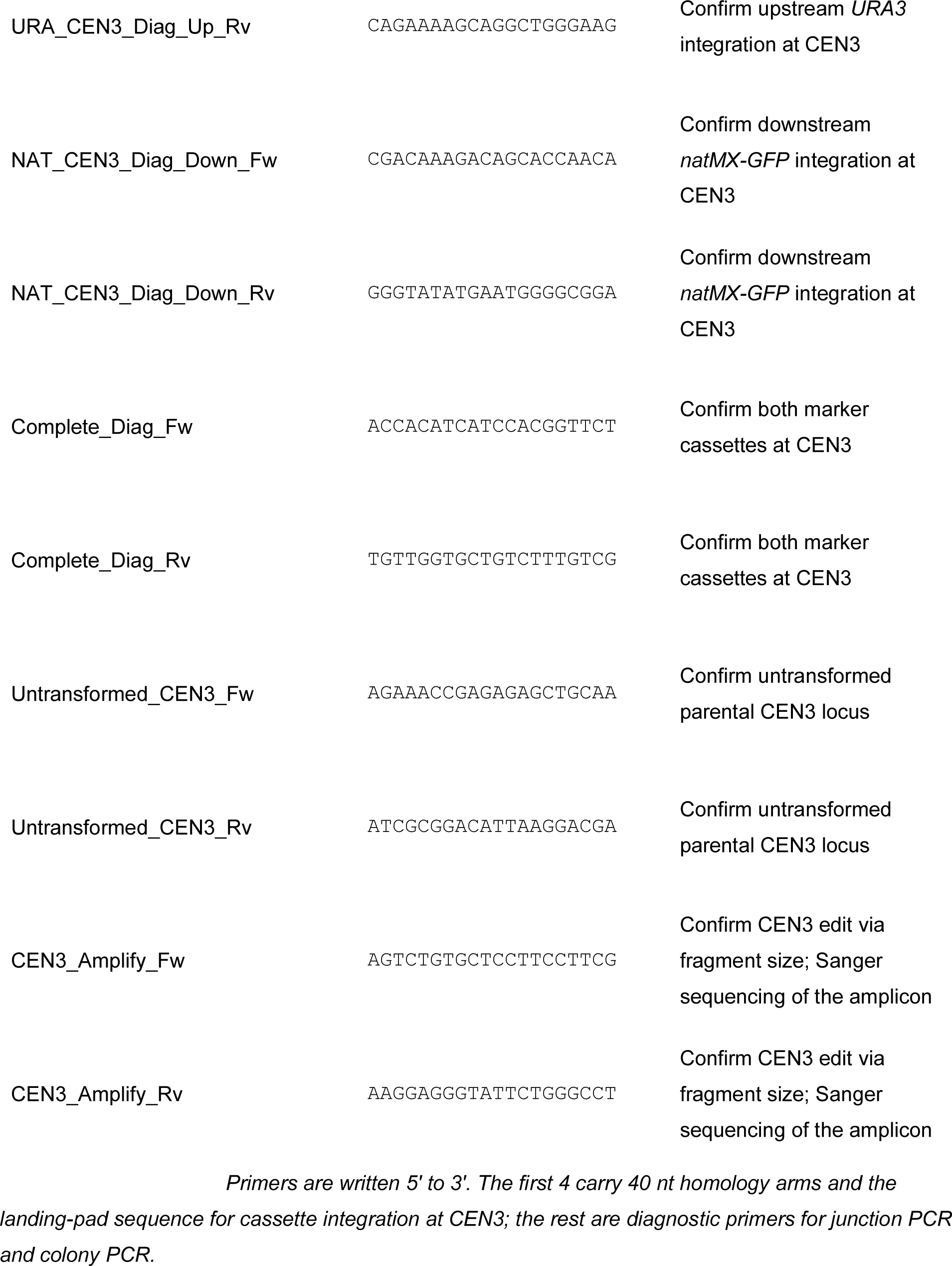
Primers used for CEN3 landing-pad integration and diagnostic PCR verification.

**Supplementary Table 3.**
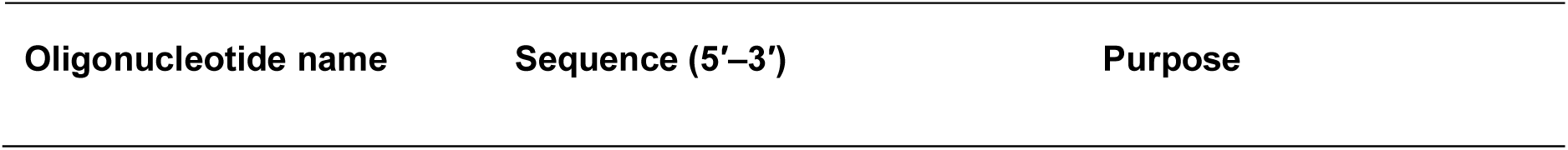
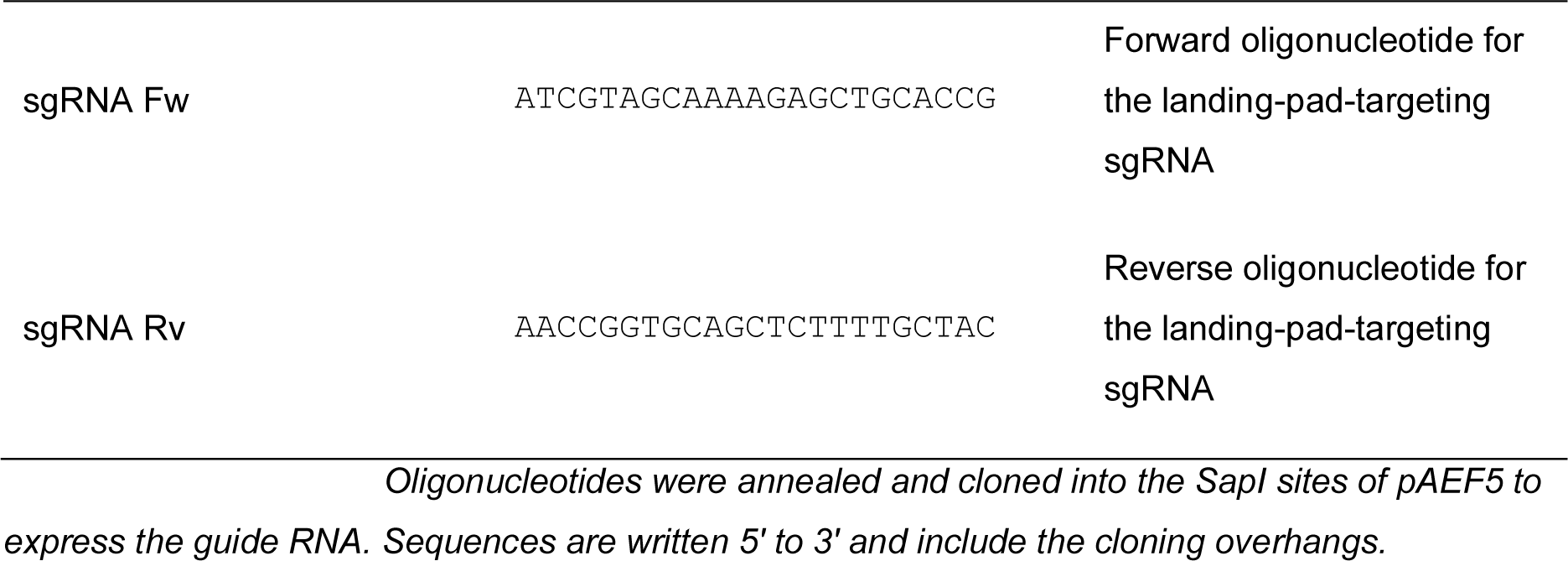
Oligonucleotides used to clone the guide targeting the CEN3 landing pads.

**Supplementary Table 4.**
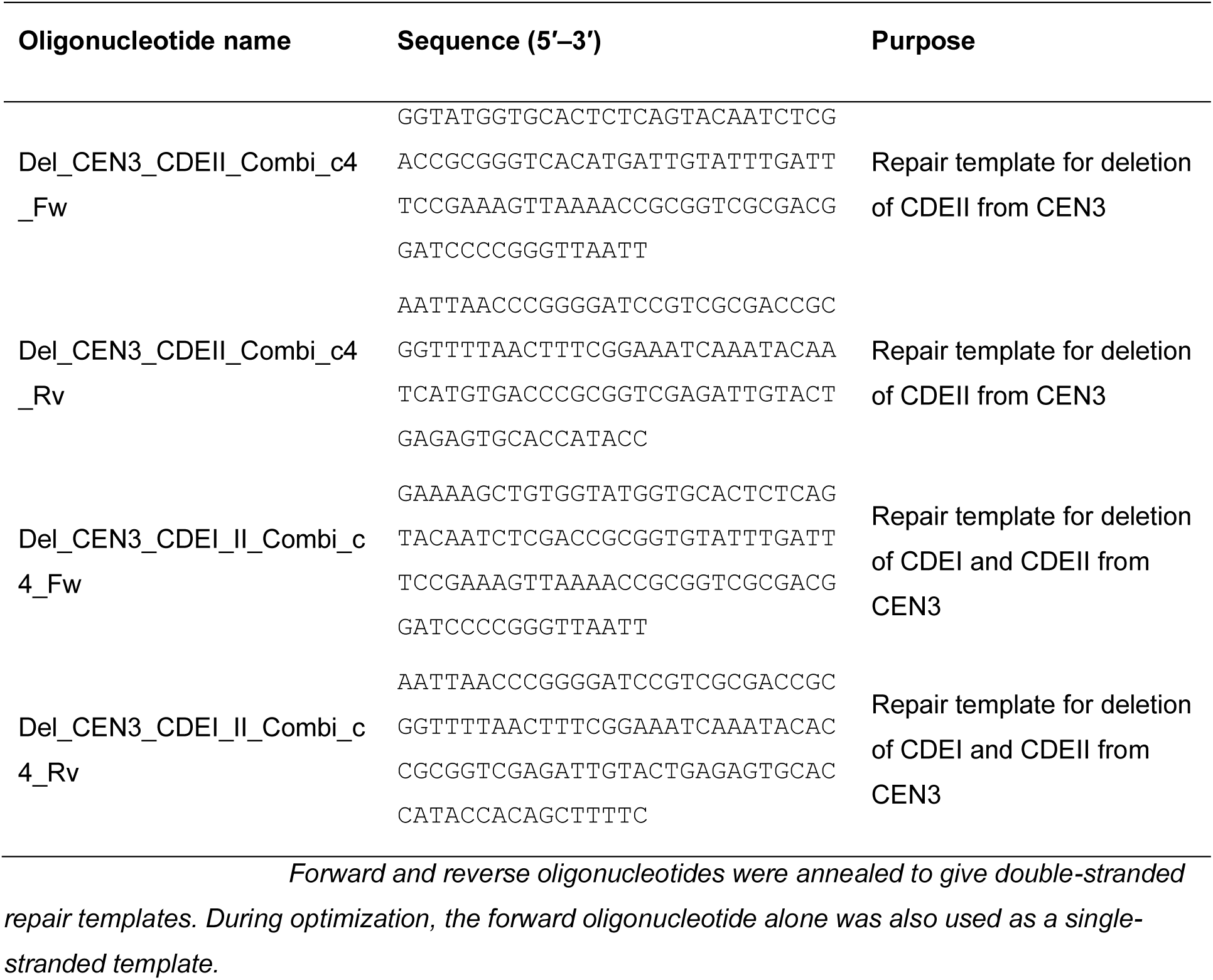
Repair-template oligonucleotides used to construct CEN3-cdeIIΔ and CEN3-cdeI,IIΔ.

**Supplementary Table 5.**
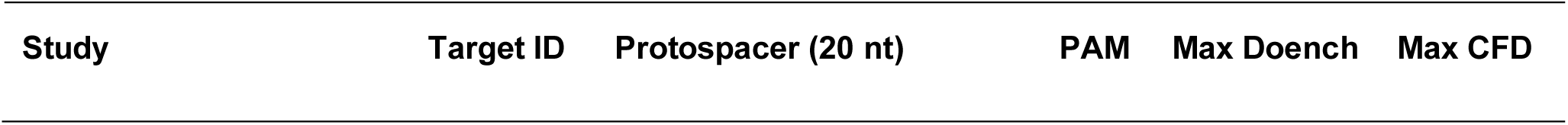
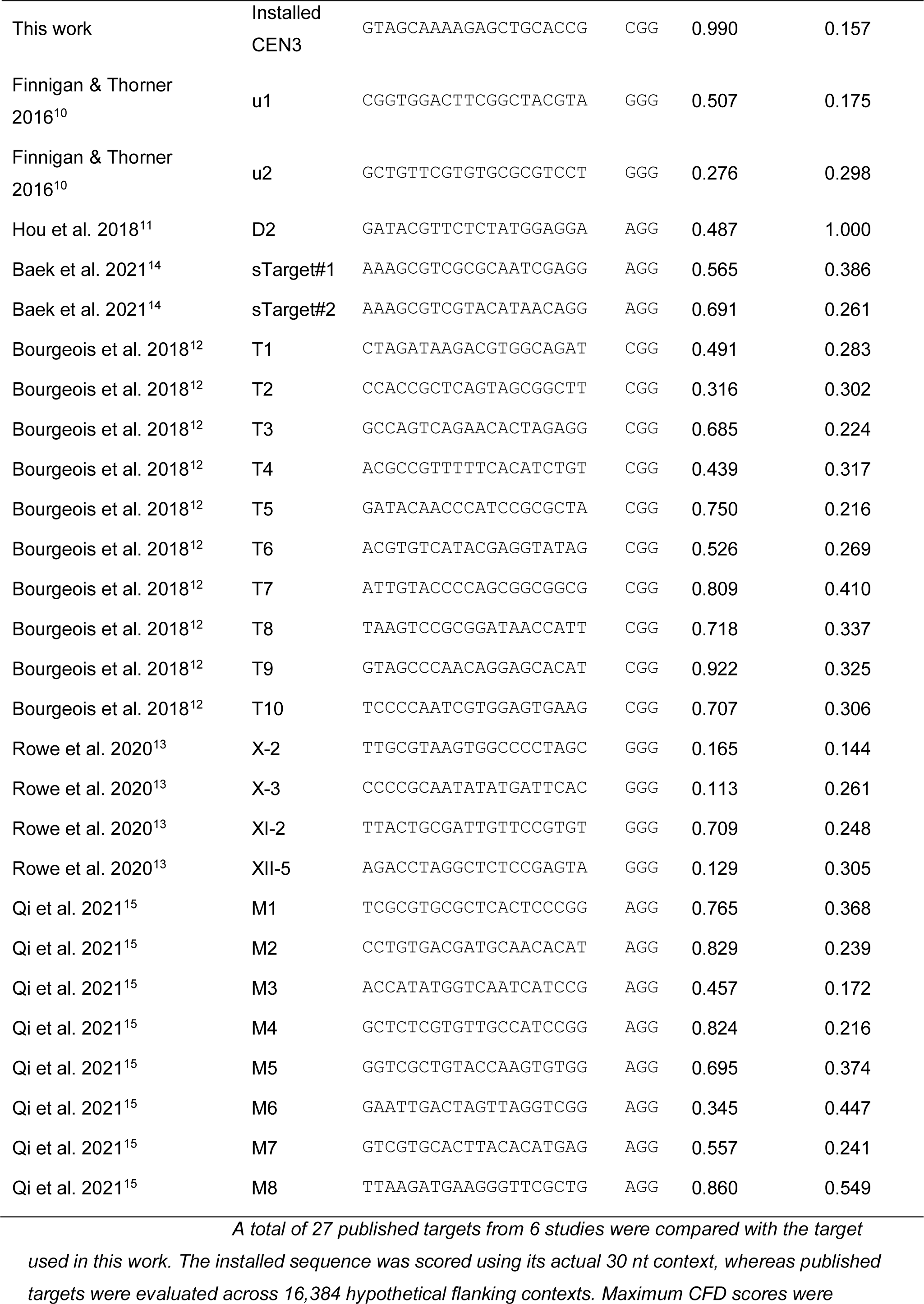
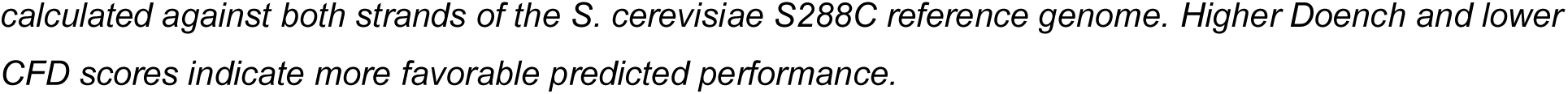
Predicted Cas9 activity of published landing pads and the design used here.

